# Circadian rhythms can predict wheat yield potential at high temperature

**DOI:** 10.64898/2026.12.17.775003

**Authors:** Christopher R. Buckley, Apriadi Situmorang, Joshua M. Boyte, Scott A. Boden, Michael J. Haydon

## Abstract

Plants gain a fitness advantage when their circadian rhythms are synchronised with daily environmental cycles. Here, we identified variation in temperature responsiveness of wheat circadian rhythms and explored its influence on yield traits at elevated temperature. We show that genotypes that have circadian period closest to 24 h, high rhythm amplitude, or stable period across temperatures produce more grain in warm temperature and highest grain production in genotypes with all three circadian traits. We found a circadian clock-associated maturity marker *Eps-D1* negatively affects grain weight and grain number at high temperature. Our results suggest that circadian rhythms of many wheat cultivars might be mismatched with their environment and establish a framework for circadian rhythm traits as promising markers of temperature resilience in cereal crops.

## Main text

Plants have evolved circadian clocks to calibrate their internal biology with daily and seasonal environmental cues. A mismatch between the internal circadian rhythm and the external day:night cycle compromises photosynthesis, growth and survival (1). Crop varieties can exhibit differences in circadian rhythms because breeders have selected for variation in flowering time, which is controlled by the clock (2). This circadian variation can have negative consequences for circadian controlled traits (3), but matching growth conditions with the internal biological clock can improve crop yields (4).

Resilience of crop yield to elevated temperature is a priority breeding target. A key feature of circadian clocks is temperature compensation, which ensures that the pace of circadian rhythms is maintained across physiological temperature ranges. The rate of biochemical reactions typically more than doubles over a 10ºC shift (Q_10_ temperature coefficient > 2), whereas the temperature coefficient for circadian period ranges between 0.8 to 1.2 for most species (5). Numerous circadian clock components have been reported to affect temperature compensation (5). *EARLY FLOWERING 3* (*ELF3*) is notable as a core circadian clock gene in plants that is proposed to act as a thermosensor (6), and genetic variation in *ELF3* affects temperature responses in natural populations (7). *Earliness per se (Eps)* is a widespread QTL in wheat that affects flowering time, and is attributed to *TaELF3-D1* (8). Given the established relationships between circadian rhythms and temperature, we sought to determine whether temperature-dependent circadian traits could be predictive of yield resilience in a cereal crop.

We measured circadian rhythms at 17ºC and 27ºC in the Australian wheat cultivar Mace using delayed fluorescence (DF) (Figure 1A). Mean circadian period at 17ºC (period_17_) was 22.1 h, and 22.5 h at 27ºC (period_27_). The difference was not significant, which is consistent with a Q_10_ of 1.02, suggesting effective temperature compensation in this cultivar. Mean amplitude of DF was significantly higher at 27°C (amplitude_27_=2924) compared to 17°C (amplitude_17_=1959).

**Figure 1:**
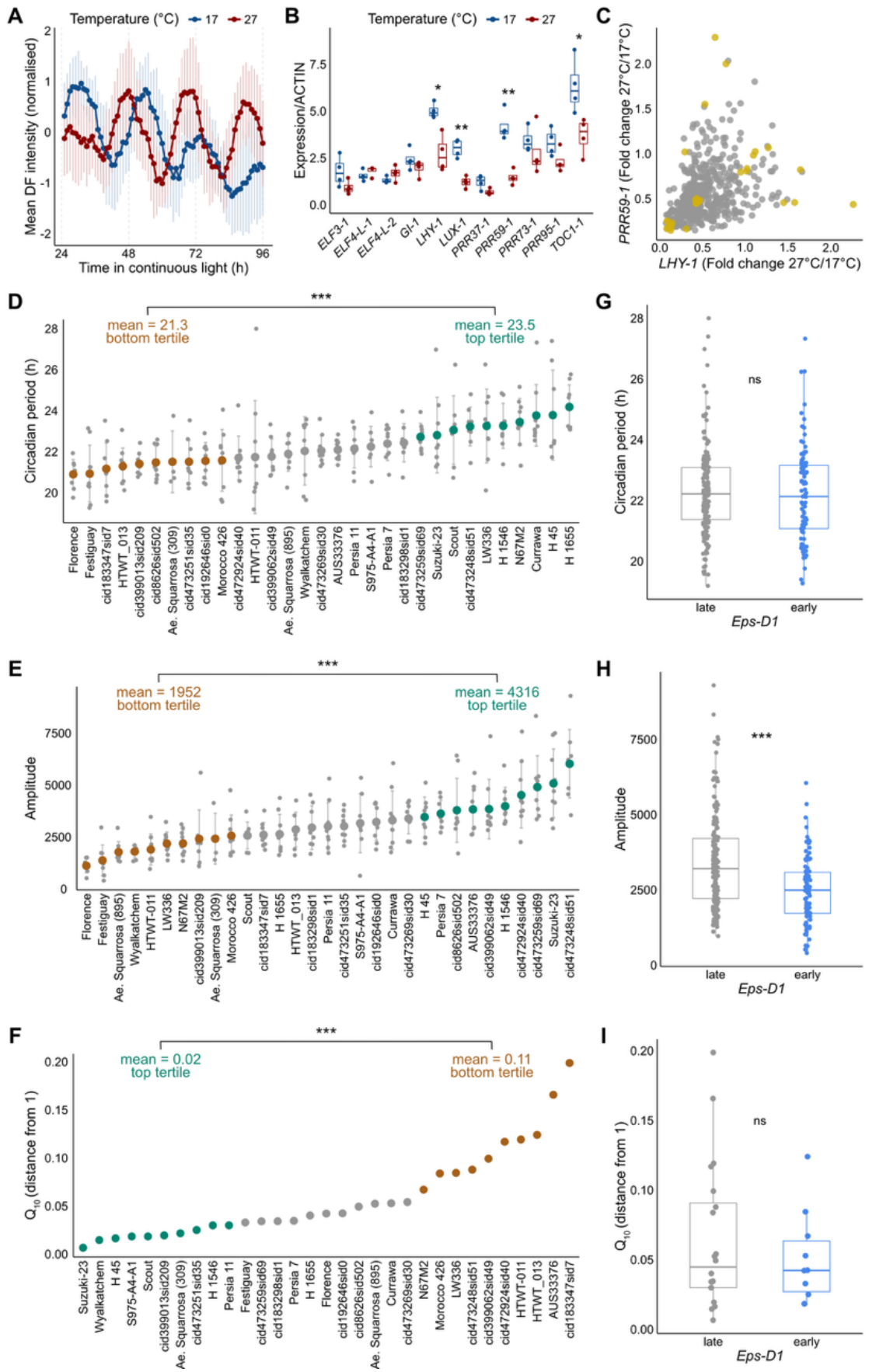
Diversity of wheat circadian rhythms at high temperature. **A**, Circadian rhythms of normalised delayed fluorescence (DF) in wheat cv. Mace at 17°C (n=25) and 27°C (n=14). Means±sd. **B**, Expression of clock genes in Mace at 17°C and 27°C. n=4. \**P*<0.05 \*\**P*<0.01, Welch’s *t*-test. **C**, Fold change (27ºC/17ºC) of *LHY* and *PRR59* expression in 541 lines. Gold points are 31 lines selected for phenotyping (D-I). **D**, Circadian period of DF at 27°C (n=9) **E**, Amplitude of DF at 27°C (n=9). **F**, Q_10_ temperature coefficient (mean period_27_/period_17_), expressed as distance from 1. Means±sd. Top (turquoise), middle (grey) and bottom (bronze) tertiles are indicated. \*\*\**P*<0.001, Welch’s *t*-test. **G**, Circadian period of DF at 27°C, **H**, Amplitude of DF at 27°C, **I**, Q_10_ temperature coefficient of circadian period (distance from 1) in *Eps-D1-*late (n=176) *Eps-D1-*early (n=87) lines. \**P*<0.05 \*\**P*<0.01, Welch’s *t*-test; ns, not significant.

To identify potential transcriptional markers for circadian temperature response in wheat, we used RT-qPCR to measure transcript levels following 2 h heat exposure in Mace. Expression of multiple clock genes was significantly lower at 27ºC compared to 17ºC (Figure 1B). *TaLHY* and *TaPRR59* were chosen as suitable marker transcripts to screen for transcriptional temperature-responsiveness in 541 diverse wheat lines (9). We detected substantial variation in transcriptional responses and chose 31 lines that represent the spectrum of variation (Figure 1C). We measured circadian rhythms of DF in the 31 lines and found a wide variety of circadian phenotypes, exemplified by period_27_ (Figure 1D), amplitude_27_ (Figure 1E), and Q_10_ of circadian period (Figure 1F). Within these lines, the genotype at *ELF3-D1* did not confer a significant difference in period_27_ or Q_10_ (Figure1G,I), but lines with the *Eps-D1-*early allele had significantly lower amplitude_27_ (Figure 1H).

Based on evidence that circadian resonance improves plant performance (1,4) and our observed effects of temperature on circadian rhythms in wheat (Figure 1), we reasoned that three circadian traits might be most informative for wheat performance at warmer temperature: circadian period_27_ close to 24 h for circadian resonance; Q_10_ of circadian period close to 1 for resilience to temperature shifts; and higher amplitude_27_ for rhythmic robustness at warm temperature. To measure crop performance at warm temperature, we grew the 31 wheat lines in a glasshouse and exposed plants to 27°C from stem elongation to 15 d after anthesis and measured grain weight, grain number, and spike number per plant. We detected significant correlations with period_27_ (Figure 2A-C) and significant differences for all three yield traits between the top and bottom tertiles of period_27_, which have a mean period of 23.5 and 21.3 h, respectively (Figure 2D-F). For amplitude_27_, a significant correlation was observed only with grain weight (Figure 2G-I). The top tertile for amplitude_27_ had significantly higher mean grain weight and number, but not spike number, compared to the bottom tertile (Figure 2J,K,L). We found no significant association between any of the yield traits and the distance of Q_10_ from 1 (Figure 2M-O), and no difference in yield traits between the top and bottom Q_10_ tertiles (Figure 2P-R). It is possible the significant differences between tertiles are artefacts of breeding structure. We assessed the relatedness between lines across ∼30,000 genomic loci but found no significant difference in mean pairwise identity-by-state (IBS) between any of the tertiles (Dataset S1).

**Figure 2:**
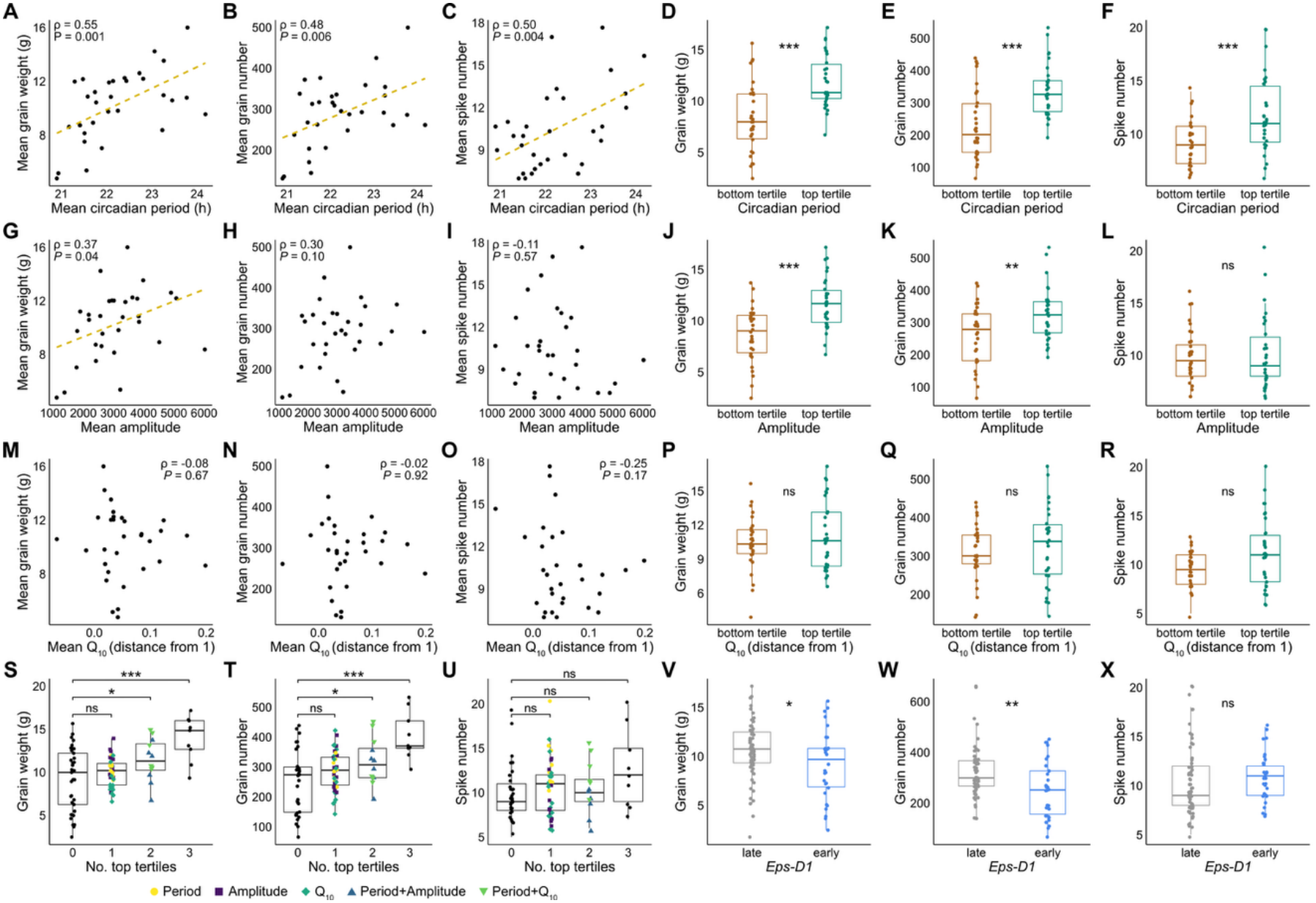
Circadian rhythms are associated with yield traits at high temperature. **A-C**, Mean yield traits at 27°C versus mean circadian period at 27ºC. **D-F**, Distribution of yield traits in lines from top and bottom circadian period tertiles. **G-I**, Mean yield traits at 27ºC versus mean amplitude at 27°C. **J-L**, Distribution of yield traits in lines from the top and bottom amplitude tertiles. **M-O**, Mean yield traits at 27ºC versus Q_10_ (distance from 1) of circadian period. **P-R**, Distribution of yield traits in lines from top and bottom Q_10_ tertiles. **A-C,G-I,M-O**, Significant correlations indicated by dashed line, Pearson’s product-moment correlation. **D-F, J-K, P-R**, \*\**P*<0.01 \*\*\**P*<0.001, Welch’s *t*-test; ns, not significant. n=30 each tertile. **S**, Grain weight, **T**, Grain number, and **U**, Spike number of wheat lines categorized by number of lines in top circadian tertiles (period_27_, amplitude_27_, Q_10_). \**P*<0.05 \*\*\**P*<0.001, Welch’s *t*-test; ns, not significant. 0 tertiles, n=33; 1 tertile, n=39; 2 tertiles, n=12; 3 tertiles, n=9. **V**, Grain weight, **W**, Grain number, and **X**, Spike number of wheat lines with *Eps-D1-*late (n=72) or *Eps-D1-*early (n=30) alleles. \**P*<0.05 \*\**P*<0.01, Welch’s *t*-test; ns, not significant.

We next considered whether combinations of circadian traits could provide stronger prediction of performance at warm temperature. We grouped the 31 lines according to the number of top circadian tertiles they were found in. We observed a stepwise increase in grain weight and grain number with the number of top tertiles (Figure 2S,T). Wheat lines that were present in the top tertile for all three circadian traits had significantly higher grain weight and grain number by 1.5-fold and 1.6-fold, respectively, compared to those present in none (Figure 2S,T). Interestingly, there was no association between spike number and the number of top tertiles, perhaps reflecting that spike number is a developmental trait controlled by distinct pathways (10).

Finally, we assessed the effect of *ELF3-D1* on the three yield traits at warm temperature (Figure 2V-X). We found no significant effect of *Eps-D1* allele on spike number (Figure 2X), but lines with an *Eps-D1-*early allele had significantly lower grain weight and grain number (Figure 2V,W). This might be attributable to rhythmic robustness, since the *Eps-D1-*early allele was associated with lower ampltude_27_ (Figure 1H), which was negatively associated with yield traits (Figure 2G,J,K). The *Eps-D1-*early allele conveys quicker maturity and is widespread among elite wheat cultivars (8). The polymorphism is a ∼300 bp indel within intron 2 of *ELF3-D1* (11). Variation within *ELF3* intron 2 in Arabidopsis affects temperature responses and expression of an alternative transcript, *ELF3*β (7,12). A similar mechanism could explain the *Eps-D1* QTL. Our observation that *Eps-D1-*early significantly decreased grain production at warm temperature is of high potential importance for global wheat breeding.

Our results indicate that circadian resonance at a given temperature is a predictor of yield potential at that temperature. However, circadian rhythms can also be affected by numerous other signals, including light and nutrient status (13). Thus, genotypes that exhibit circadian resonance in one environment might not achieve resonance in another. For temperature, this can be mitigated by considering Q_10_, but more work is required on how various environmental conditions affect circadian resonance of cultivars. Our findings suggest that breeding for circadian resonance (period close to 24 h), robustness (high amplitude) and stability (Q_10_ close to 1) could support yield retention in warmer climates. Although we do not yet know the genetic basis of all these traits in wheat, our data suggest *Eps-D1* affects the robustness of circadian rhythms (Figure 1H). Further research is required to facilitate identification of additional circadian QTLs.

## Materials and Methods

### Plant materials

The Australian cultivar Mace was used within preliminary circadian rhythm phenotyping and circadian clock gene expression analyses. Mace seed was obtained from Australian Grains Genebank (AGG). A panel of 541 wheat lines was used for the expanded screen of clock gene expression. Of these, 480 accessions originated from a diversity collection described by Garcia et al. (9) and 61 accessions were derived from the CIMMYT (International Maize and Wheat Improvement Centre) Elite Diversity Panel International Experiment (EDPIE) collections. A subset of 31 lines from the 541-line panel were used for downstream analyses.

### Delayed leaf fluorescence imaging

Delayed leaf fluorescence (DF) imaging was performed according to Buckley et al. (3), with modifications. Wheat seeds were sown in a mix of sterilised potting soil with 4.5 g/L Osmocote 6-9 month slow-release fertiliser in 8-cell seedling trays and grown in controlled environment cabinets (Conviron), with 12 h light (150 µmol m^-2^ s^-1^, 17ºC), 12 h dark (13ºC). DF was imaged in the second leaves of plants 21 days after sowing (DAS). Leaf sections (0.5 cm in length) were dissected from excised leaves (cut 3 cm from the leaf tip) of individual plants for each biological replicate and placed on wells of black 96-well microplates (Greiner) containing 300 μL 0.5% agar (type M; Sigma-Aldrich), arranged according to a randomised controlled block design. Leaf sections were imaged using a Retiga LUMO charge-coupled device (CCD) camera (Teledyne Photometrics) fitted with a 25 mm f/0.95 lens housed within a temperature-controlled light-tight refrigerated incubator (Labec). Light (>45 µmol m^-2^s^-1^) was provided by two LB3 red/blue LED panels (Photek). The lights and camera were controlled by beanshell (bsh) scripts in µManager version 2.0 (14). DF was measured in 120 h of continuous light (LL) by 1 min camera exposure in the dark, following 59 min of light. Continuous light and temperature conditions (either constant 17ºC or 27ºC) began at ZT0. Camera properties were binning = 4×4, gain = 1, readout rate = 0.650195 MHz 16 bit. DF was measured in leaf sections from image stacks as integrated density using ImageJ (NIH). Timeseries data were uploaded to BioDare2 (15) for period analysis using the fast Fourier transform non-linear least squares (FFT*-*NLLS) method (16). Data were detrended according to the amplitude and baseline detrending method and analysis was performed using a 24 - 96 h window. Estimates of circadian period that fell outside of the range of 24 h ± 5 h were excluded. Time series intensity data presented are Z-score normalised.

### RT-qPCR

#### Pilot experiment with cv. Mace

RT-qPCR was undertaken in two stages. First, an initial survey of clock gene expression in cv. Mace was performed. For this, Mace seeds were sown in a mix of sterilised potting soil with 4.5 g/L Osmocote 6-9 month slow-release fertiliser in 8-cell seedling trays and grown in controlled environment cabinets (Conviron), with 12 h light (intensity, 17ºC), 12 h dark (13ºC) until 20 DAS and maintained at 17ºC/13ºC or transferred to 27ºC/23ºC at dawn (ZT0). Shoot tissue was harvested 2 h after heat treatment. Four biological replicates were harvested from each treatment. Samples were immediately flash frozen in liquid nitrogen and stored at -80°C. Frozen leaf tissue was ground to a fine powder in liquid nitrogen-cooled mortar and pestles. RNA was extracted using ISOLATE II RNA Plant Kit (Meridian Bioscience). cDNA was produced from 0.5 µg DNase-treated RNA in 10 µl reactions of Tetro cDNA synthesis kit (Meridian Bioscience) using oligo(d)T primer. 8 µl PCR reactions were performed in technical duplicate with SensiFAST SYBR No-ROX (Meridian Bioscience) with 5 ng cDNA and 200 nM primers on a CFX Opus 384 Real-time PCR System (BioRad). Mean PCR reaction efficiencies were calculated for each primer pair with LinRegPCR (17) and used to calculate gene expression levels (PCR efficiency^-Ct^). Gene expression was normalised to the expression of *TaACTIN-A* (*TraesCS1A02G274400*). Primer pairs were designed to universally amplify all three homoeologue copies of each clock gene. Primer sequences are as follows: *TaACTIN-A*, F: AGAGTCGGTGAAGGGGAC, R: AGGCAAGCACCATGCAAT; *TaELF3-1*, F: AGCATCTTGGCCCCGTTTTA, R: AAAGGCGGGAAGTACATCGG; *TaELF4-L-1*, F: GATTCTGATCCAGGAGATCACCC, R: GCAGGAGAGGGCGTTGTAGAG; *TaELF4-L-2*, F: CGCACGCAGAATTAGATCAGG, R: TCCGGTTCTTCTCCAGGATC; *TaGI-1*, F: TCAGCTAATTCAAAGTTGCTATCCA, R: AATTGGATGTACAACTGCATGACC; *TaLHY-1*, F: AACCCCACAGTACATGCAGC, R: AGAAGACCTTGTGTTGCCCA; *TaLUX-1*, F: CACCTGGGGATCAAGAGCG, R: ACGTAGAGGCGGTACTTCTGG; *TaPRR37-1*, F: ACAGAGGTCTTCATGCACGG, R: AACTGAGGACCGTGCCCATC; *TaPRR59-1*, F: TGATACGAGAACCCTGAACCAC, R: GCATCACCAGCGTTACCAAA; *TaPRR73-1*, F: GTGAAAACGAACTCCACCTGC, R: GCCCATGTCATTGTTGTTGCT; *TaPRR95-1*, F: TGTCGTCCAAGTGATCCTGG, R: GATCGCAGCACCCTTTGAAT; *TaTOC1-1*, F: CAGAATGTGTGGTCGTCGGT, R: CCTAACAAACTGACCCCGCA. Gene IDs have previously been reported (3).

#### Screen of 541 lines

Plants were sown in cocopeat mix (supplied by South Australian Research and Development Institute; SARDI) in 28-cell seedling trays and grown in a walk-in controlled environment room with 14 h light (600 µmol m^−2^s^−1^, 17ºC), 10 h dark (12ºC) until more than half of the fourth leaf was visible (Zadok scale Z14) and maintained at 17ºC/12ºC or transferred to 27ºC/22ºC at ZT2. The fully expanded third leaf was collected and flash-frozen after two hours of treatment in both conditions (ZT4). Three biological replicates were harvested from each treatment. RNA was isolated from 40-50 mg of finely ground frozen tissue, using MagMAX Plant RNA Isolation Kit (ThermoFisher). cDNA was produced from 1 µg RNA using iScript cDNA Synthesis Kit (Bio-Rad). RT-qPCR reactions were performed in technical duplicate and used 2X GoTaq qPCR Master Mix (Promega), 12.5 ng of total cDNA, 200 nM primers and were run on a QuantStudio 12K Flex (Applied Biosystems). *TaLHY-1* and *TaPRR59-1* expression was normalised to the expression of *TaACTIN-A* and *TaGAPDH* (*TraesCS5A02G495100, TraesCS4B02G323000, TraesCS4D02G319400*). *TaGAPDH* primer sequences, F: TCATCAACGACAGCGGAG, R: GACGCTGATGGTCTCGTTG. Fold change was calculated as normalised expression under heat/normalised expression under control.

#### *ELF3* genotyping

DNA was extracted from wheat leaf tissue using an SDS-salt-isopropanol extraction. The presence of a ∼300-bp deletion within intron 2 of *TaELF3-D1* was confirmed using PCR, with primer sequences (F: CAACGGCGCTTCTAATCTG, R: AAACCCGCTGCTGACTGTATA) and reaction conditions derived from Wittern et al. (11).

#### Relatedness analysis

Twenty eight of the 31 lines included in this study have been genotyped using the Illumina iSelect 90K SNP array (9). Genotype data were filtered for minor allele frequency (MAF) > 0.05, leaving 29,425 SNPs. Relatedness between lines was assessed by computing a pairwise identity-by-state (IBS) kinship matrix using PLINK 2.0 (18). Mean relatedness for each line was calculated by averaging pairwise IBS values between each of the other lines within given circadian rhythm tertiles.

#### Measurement of yield-related traits

A subset of 31 lines were selected for assessment of yield traits at high temperature. The experiment was conducted in a randomised block design with three biological replicates. Plants were grown in 3.7 L of 50/50 soil mix (provided by SARDI). The growing season was from November 2025 until March 2026. Plants were grown in an ambient temperature glasshouse (average 23.2ºC) until stem elongation stage (Zadok scale Z32) and then transferred to a high temperature glasshouse (average 27.7ºC). Plants were returned to the ambient temperature glasshouse 15 days after anthesis and remained there until harvest. During the experiments all plants were manually watered at regular intervals. Prior to threshing, spikes were dried at 37ºC for 7 days and hand-threshed and cleaned manually. A Contador seed counter (Pfeuffer) was used for seed counting.

## Acknowledgments

Funded provided by the Grains Research & Development Corporation (UOA2305-009RTX).

